# Assembling the ant tree of life through scalable phylogenetic synthesis

**DOI:** 10.64898/2026.11.30.768892

**Authors:** Eddie Pérochon, Cleo Bertelsmeier, Marek L. Borowiec

## Abstract

Understanding the history of biological diversification requires comprehensive and up-to-date species-level phylogenies, but assembling them remains a bottleneck. Ants are an exceptional model for evolutionary biology, combining extraordinary species diversity with repeated evolutionary transitions in morphology, behavior, and ecology, thereby providing unparalleled opportunities to investigate the origins and drivers of biodiversity. Meanwhile, rapid accumulation of phylogenetic data for ants is quickly rendering existing family-wide phylogenies incomplete. A reproducible and continually updated ant macrophylogeny would provide valuable resources for ecologists and evolutionary biologists. To achieve that, we constructed a complete genus-level chronogram and integrated it with species-level studies to produce the most comprehensive phylogeny of ants to date, containing 4,345 tips (ca. 29.9% of ant species) and assembled using a novel strategy combining advantages of grafting and supertree approaches. We use it to assess taxonomic and geographic biases in ant phylogenetic studies and outline future directions in this area. We also provide user-friendly R tools to reproduce and apply our workflow. The result is a continually updatable phylogenetic resource for a major clade, which we make available online (https://ant-tree.org/) along with a general macrophylogeny synthesis pipeline (*MacroPhyloMaker*). Taken together, these resources will facilitate comparative biology research in ants and other taxa.

## INTRODUCTION

Ants (family Formicidae) are a diverse and ecologically dominant clade of insects with 14,529 currently recognized extant species [1]. They exhibit an incredible diversity of morphology and behavior [2–4] and are distributed worldwide [5,6], making them a major model system for comparative biology. In recent years, ants have served as a model for studies investigating large-scale ecological and evolutionary patterns, including latitudinal diversity gradients, trait evolution, coevolutionary dynamics, diversification history, regionalization of faunas, and community phylogenetics [6–13]. These studies are increasingly complemented by extensive digital resources on species distributions, ecology, traits, genomics, and morphology [3,5,12,14,15]. This increasing number of studies is generating strong demand for up-to-date phylogenies with high species coverage. However, widely used phylogenies are based on earlier syntheses [7,16] that have now become out of date as they cannot incorporate the rapid expansion of phylogenetic and taxonomic data from the past decade. Of the 59 ant phylogenetic studies used in this study, 41 were published after 2018 (Table S1). Collectively, recent studies provide phylogenetic information for a substantially increased fraction of described ant diversity, highlighting both the feasibility and the need for updated, integrative phylogenies. “Macrophylogenies” (i.e., phylogenetic trees with large numbers of tips) usually represent a near-complete or complete species-level representation of a large clade [17]. Such trees have been constructed for well-studied and charismatic clades, mostly vertebrates such as fishes [18], amphibians [19], squamates [20], birds [21,22], mammals [23], and seed plants [24]. However, building comparable resources across the tree of life remains challenging because phylogenetic information is dispersed across studies, constructed from heterogeneous data, and often incomplete. Insects, including ants, are a typical example of this problem; their incredible diversity coupled with difficult taxonomy often results in scattered phylogenetic data, even though species coverage of published studies approaches that of more charismatic animals for some clades.

In ants, recent efforts have resulted in a large amount of phylogenetic data. First, modern phylogenomic studies have substantially clarified higher-level relationships. A global genus-level phylogeny inferred from genomic data includes >80% of genera and captures nearly all described species diversity [25]. Of 348 currently recognized genera [1], most have well-supported placements supported by multilocus or genomic data, with the remainder assignable to subfamilies or genus groups based on existing evidence. In parallel, species-level phylogenetic information has accumulated for major lineages: 15 of the 20 most speciose ant genera have published phylogenies, often based on multilocus, RADseq, or UCE datasets, and many studies overlap in taxon sampling and scope (Tables S1, S2, S3). Although some taxonomic challenges remain—most notably non-monophyletic or nested genera (e.g., *Ancyridris, Lasiomyrma, Propodilobus, Strongylognathus* [26], *Stigmatomma* [27], *Proceratium* [28], *Cyphomyrmex* [29], *Formicoxenus* [30], *Monomorium, Rogeria, Syllophopsis* [31,32], and *Rossomyrmex* [33,34]— these affect only a small fraction of overall diversity and are already reflected in existing phylogenies, with taxonomy lagging.

Overall, ants possess (1) a robust and increasingly comprehensive backbone phylogeny, (2) numerous partially overlapping phylogenetic studies at finer taxonomic scales, and (3) continuously curated, publicly available taxonomic resources. They represent an example of a clade with rich but scattered phylogenetic data, making them a particularly suitable group to create a macrophylogeny.

General strategies for building macrophylogenies can be broadly classified into supermatrix, supertree, and grafting or merging approaches. First, supermatrix approaches concatenate available sequence data to infer a single tree, ensuring consistency of inference but requiring compatible data and substantial computational effort (e.g., *OneTwoTree* [35]; *SuperCRUNCH* [36]; *Auto-phylo* [37]; *PhyloFisher* [38]). Second, supertree methods combine topological information from multiple source trees, often accommodating heterogeneous datasets [39–41]. A distinct class of supertree methods operates directly on chronograms, merging them by reconciling their divergence-time estimates rather than only their topologies [40,42,43]. Supertree methods were designed to combine overlapping trees and can, in principle, retain every sampled species. However, this comes at a cost: existing methods are typically designed around a single criterion of topological consensus, temporal consistency, or taxonomic placement and offer limited control over the remaining properties. A third class of approaches is merging, which combines trees using phylogenetic or taxonomic information. This typically consists of grafting species onto large backbone trees using taxonomic hierarchies, often placing taxa at the genus or family level as unresolved polytomies [44–50]. Merging approaches are particularly well-suited to clades where multiple overlapping phylogenetic studies and well-developed taxonomies are available, as they can preserve expert-inferred relationships while remaining computationally efficient and flexible to heterogeneous data sources. Merging does, however, have an inherent limitation: when several partially overlapping phylogenetic studies cover a clade, a grafting approach must commit to a single source tree, omitting taxa found only in the other trees.

Recent dynamic synthesis workflows have shown that public tree repositories, curated taxonomies, and versioned pipelines can produce complete, updatable macrophylogenies. Notably, a recent study assembled the bird tree from hundreds of published phylogenies [22]. However, such approaches are optimized for phylogenetic synthesis where many global and high-coverage phylogenies are available. Many clades (including ants) present a different problem: a robust dated backbone exists, but species-level information is scattered across partially overlapping studies that differ in scale, taxon sampling, and calibration. Existing approaches therefore leave a gap: supertree methods can integrate many inputs but offer limited control over backbone structure and temporal fidelity, and grafting approaches preserve source trees but often exclude species found in alternative overlapping studies. We address this gap with a hybrid workflow (*MacroPhyloMaker*; https://anonymous.4open.science/r/macro-phylo-maker-project-FB37/) that combines user-controlled clade-by-clade grafting with a time-informed synthesis step for species left unplaced by direct grafting.

Applying this workflow to ants, we assembled the most comprehensive time-calibrated phylogeny of ants to date, encompassing 4,345 tips (29.9% of all ant species). We then added the remaining valid taxa using current taxonomy and stochastic polytomy resolution [51]. The resulting trees provide a framework for ant macroecology, diversification, trait evolution, and community phylogenetics that is easily accessible and will be updated as new phylogenetic data become available (https://ant-tree.org/). The workflow itself provides a reproducible strategy for building and updating macrophylogenies in other clades where phylogenetic knowledge is substantial but distributed across heterogeneous source trees.

More broadly, our study demonstrates how large, reproducible phylogenetic resources can be built at a fraction of the computational cost of supermatrix approaches and without high-performance computing resources. By operating directly on published trees, preserving source tree topology and timescale, and recording the decisions made to integrate them, the approach makes large, updatable macrophylogenies easier to build, maintain, and share as new data become available.

## RESULTS and DISCUSSION

### New sets of trees for comparative biology of ants

We generated a series of time-calibrated ant macrophylogenies, including a complete genus-level phylogeny, a phylogeny comprising more than 4,345 taxa with phylogenetic data, representing a 2.5-fold increase over the most comprehensive previously published tree [16], and a complete species-level phylogeny in which unsampled species were grafted according to taxonomic and geographic information via stochastic polytomy resolution. Together, these trees constitute the most comprehensive phylogenetic resources for comparative studies of ants, made available online at https://ant-tree.org/ with the intention of being updated as new ant phylogenetic data becomes available.

The taxonomic annotation of the 4,345-taxon tree and images across subfamilies are shown in Figure 1. It includes all 16 subfamilies (100%), 348 genera (100%), 4,319 valid species (29.7%), and 26 genus tips without valid species (only non-valid or non-described species). This tree enabled us to identify geographic and taxonomic gaps in the phylogenetic coverage of ant species worldwide (Fig. 1, Fig. 2).

**Fig. 1.**
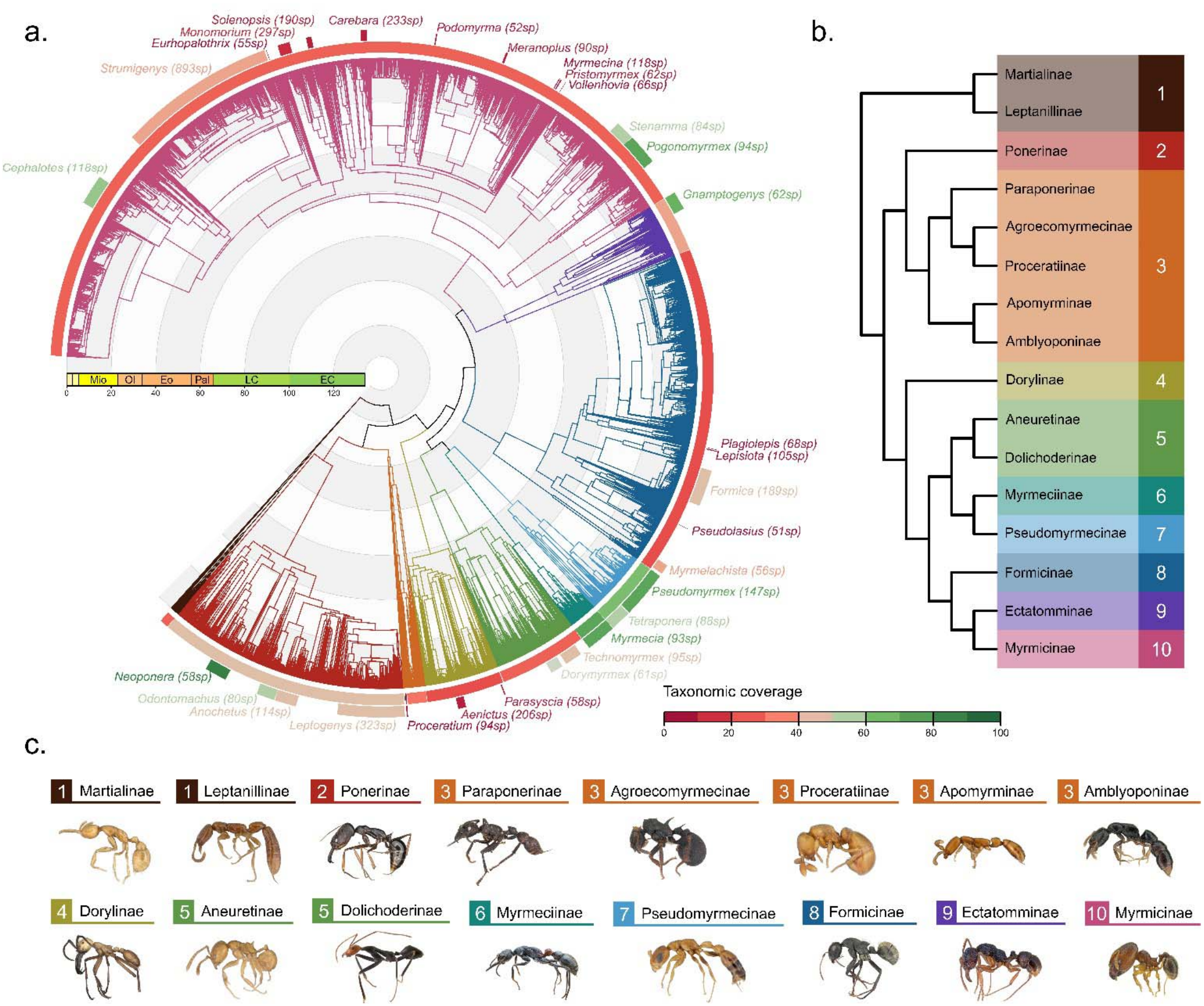
Macrophylogeny of ant species obtained with *MacroPhyloMaker* and its taxonomic coverage. (a.) Dated phylogeny of 4,345 ant taxa obtained from time-informed grafting. Branch colors correspond to clades, including one or several subfamilies (see b.). The inner circle around the tree represents the taxonomic coverage of each ant subfamily in the tree compared to their known diversity. The outer circle around the tree displays the ant genera with more than 50 known valid species, exhibiting the 25% highest and the 25% lowest taxonomic coverage in the tree compared to their known diversity. Numbers in parentheses represent the number of known valid species in each genus. The timescale is in millions of years. (b.) Topology tree of all ant subfamilies. Numbers and colors represent clades, including one or several subfamilies. (c.) Illustration of all ant subfamilies. From left to right and from top to bottom: *Martialis heureka* (CASENT0106181; Michael Branstetter), *Opamyrma hungvuong* (CASENT0178347; April Nobile), *Odontomachus assiniensis* (CASENT0270614; Ryan Perry*), Paraponera clavata* (CASENT0003165; April Nobile), *Ankylomyrma coronacantha* (CASENT0005904; April Nobile), *Discothyrea berlita* (CASENT0007016; April Nobile), *Apomyrma stygia* (CASENT0101469; April Nobile), *Stigmatomma roahady* (CASENT0002104; Estella Ortega), *Eciton hamatum* (CASENT0612205; Will Ericson), *Aneuretus simoni* (CASENT0102370; April Nobile), *Leptomyrmex erythrocephalus* (CASENT0011746; Andrea Lucky), *Myrmecia varians* (ANTWEB1060652; Luca Dittmann), *Pseudomyrmex pallens* (CASENT0178624; April Nobile), *Camponotus sericeus* (CASENT0251578; Bradley Reynolds), *Rhytidoponera chalybaea* (CASENT0106000; Michael Branstetter), and *Pheidole brownampla* (CASENT0636682; Skyler Oswald). Ant photographs courtesy of www.antweb.org.

**Fig. 2.**
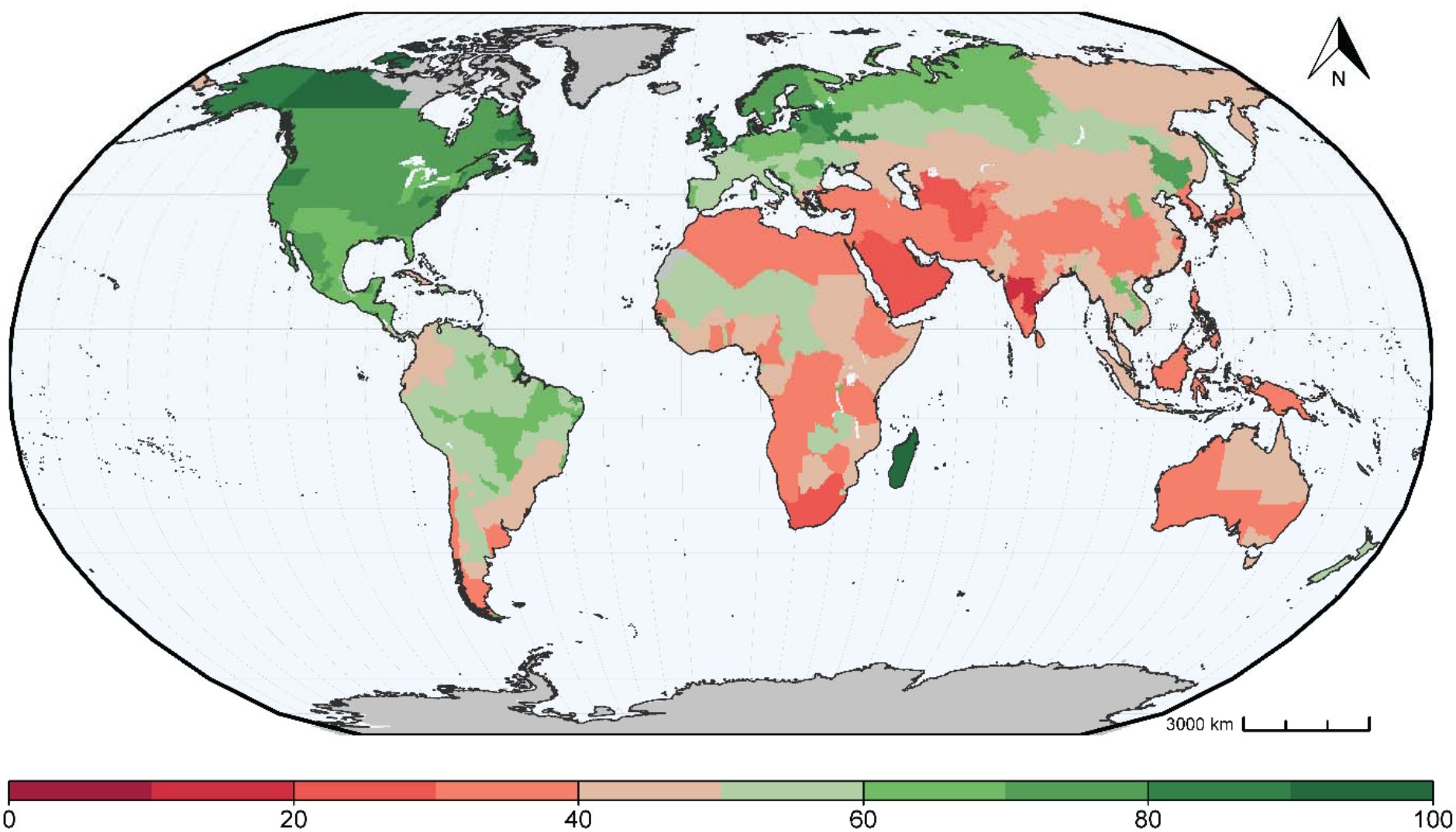
Global coverage of ant phylogenetic resources. Map of the proportion of ant species (with available geographic distributions [5]) with existing phylogenetic data across regions.

In terms of taxonomic coverage (Fig. 1, Table S5, S6, S7), diverse genera (with more than 50 species) like *Neoponera, Pogonomyrmex*, and *Myrmecia* were represented by more than 70% of valid species (Fig. 1, Table S5). Conversely, many diverse genera such as *Aenictus, Carebara, Myrmecina*, and *Solenopsis* were undersampled, with fewer than 10% of valid species present. A similar situation is observed among tribes, where large tribes (>200 spp.) range from 69.9% coverage for Pseudomyrmecini to 12.7% for Solenopsidini (Table S6). We also observed strong differences in sampling across subfamilies, with complete sampling for the monotypic subfamilies and good sampling (>60% of species) for Myrmeciinae and Pseudomyrmecinae, which received particular attention [52,53]. Even if phylogenetic studies were also dedicated to these clades [27,54–60], we observed a moderately dense sampling (20% to 50% of species) for subfamilies Ponerinae, Ectatomminae, Amblyoponinae, Dolichoderinae, Myrmicinae, Leptanillinae, Dorylinae, and Formicinae. Contrarily, Proceratiinae are greatly under-sampled, being represented by only 2.3% of their described species (Fig. 1, Table S7).

In terms of geographic distribution (Fig. 2), the coverage was positively biased toward the Northern Hemisphere, with more than 50% of species from most areas of the Nearctic and Western Palearctic regions represented in the tree. This was especially true in the Nearctic, where most regions present a coverage of more than 60% and few even exceed 85%, even though they are regions exhibiting low species richness. In these regions, the long-standing history of myrmecology as well as a greater amount of research funding translates into an easier acquisition and diffusion of phylogenetic data for ants.

As a positive outlier, the Malagasy region represents the best sampled region in the world, with 91.4% of its ant species being represented in the phylogeny. In this region, the long-standing research effort led by Dr. Brian Fisher and the phylogenetic sampling from Dr. Bonnie Blaimer allowed access to an important part of the phylogenetic diversity, as illustrated by a recent study encompassing more than 700 species [61]. This highlights the importance of long-term field sampling, especially in the Global South, to improve our knowledge

In the Southern Hemisphere and excluding Madagascar, only Neotropical regions exhibit coverages approaching those of the Northern Hemisphere, with a majority of them ranking around 50%. This could be explained by a growing interest in describing the incredible diversity they host in recent years, which has translated into a growing number of phylogenetic studies [52,62,63].

In other world regions like Afrotropics, Central and Western Asia, Indo-Malaya, and Australia, phylogenetic coverage rarely exceeded 40%. We observed particularly low coverage in the Sahara Desert, in the Arabian Peninsula, in Central Asia, in the Southern Afrotropics, and in India, where it can reach as low as 18.6% of species being represented in the tree. This can be explained by the difficulty of accessing these regions with extreme climates, by an exceptionally high ant diversity for some of them [6], or by limited research funds dedicated to their sampling.

Based on this information, we recommend that future ant phylogenetic studies focus on large genera or clades that are undersampled: Proceratiinae, Solenopsidini, *Aenictus, Myrmecina*, and *Carebara*, or on undersampled areas like deserts, the Afrotropical and Indo-Malayan regions.

### Integrating phylogenetic information across scales

In addition to time-calibrated trees of ants, our contribution presents a workflow that can be used to generate new or updated ant macrophylogenies or to create them for other taxa.

The hybrid grafting approach presented here is especially appropriate for cases where a comprehensive and well-supported backbone phylogeny is available, robust species-level phylogenies exist for most species-rich clades within the focal group, and well-curated public taxonomies can be used to fill in the gaps.

It leverages the extensive phylogenetic information available for ants across taxonomic scales, allows flexible integration of uncertainty, and is computationally efficient. The hybrid grafting approach offers advantages over alternatives for building macrophylogenies. For example, supermatrices (e.g, Autophylo, Supertree Toolkit, PhyloFisher, OneTwoTree, SuperCRUNCH) are more computationally expensive and make integration of different datasets (e.g., multilocus, e.g., UCE, and RADseq) difficult. Supertree tools (e.g., FishBase, Phylomatic, S.PhyloMaker, V.PhyloMaker, U.PhyloMaker, FishPhyloMaker) integrate disparate data sources well but may not be able to take branch lengths into account for most of them. By reserving a time-informed supertree-type grafting for the species that taxonomic grafting alone cannot place, our workflow retains topological fidelity and relative branch lengths while approaching the species completeness usually associated with supertree methods.

### Managing uncertainty and calibration choices

In this workflow, topological uncertainty is confined to taxa grafted because of missing or incomplete phylogenetic data. The backbone itself was based on a single consensus topology from Borowiec et al. (2025), which integrates uncertainty across multiple inference strategies, including coalescent and concatenated analyses, symmetry tests, by summarizing their combined bootstrap trees into a majority-rule consensus. Consequently, the primary source of uncertainty lies in node-dating analyses, which used MCMCTree to generate a Bayesian posterior sample of chronograms on this fixed topology. These posterior trees capture variation in absolute and relative ages but not in topology. A more comprehensive approach could incorporate genus-level topological uncertainty by sampling across bootstrap replicates and re-dating each tree. This would substantially increase computational demands, but it is available to future users of *MacroPhyloMaker*.

Because not every species-level study included a dated chronogram, here we used phylograms dated using node ages in the backbone trees for calibration. Integrating uncertainty in these species placements is even more challenging. Supermatrix methods are better suited for that but require extensive sequence data. In contrast, the chronos calibrations used here for species-level grafting are deterministic, meaning that source trees retain fixed relative branch lengths. When grafted onto different backbone chronograms, species-level trees differ only in absolute ages, reflecting variation in backbone age estimates rather than internal uncertainty. Injecting additional uncertainty into chronos outputs without introducing arbitrary perturbations is difficult. A fully Bayesian approach for each species-level phylogeny would be ideal but impractical given the much larger computational burden and the effort needed to procure original alignments, not undertaken for this study.

The time-informed supertree stage carries its own assumptions that temper its outputs. Recalibrating already-dated source trees with chronos is a conceptual compromise: the rate parameters it estimates have no direct biological meaning when branches are already in millions of years, so the step is best understood as a constrained rescaling onto the reference timescale rather than a dating analysis. However, these caveats do not undermine the recovered placements, which the source-tree comparison shows to be faithful (Supplementary methods and Fig. S1).

### Data availability recommendations

Collecting phylogenies for this study highlighted issues of data availability. Similar to Drew et al., (2013) and McTavish et al., (2017), we found that phylogenetic trees for published studies were often not publicly available. Of 59 species-level phylogenies considered, 36 had publicly available trees, while 23 were obtained through contacting the authors or digitizing figures (Table S1). A number of the studies have deposited trees in the now-defunct TreeBASE [66] as recently as 2015. Fortunately, this data is not entirely lost and may become publicly available again in the future (Mark Holder, pers. comm.). TreeBASE was started in 1994 and initially supported by the US National Science Foundation. It eventually became the repository of choice for phylogenetic data (alignments and tree files) and functioned until it was taken offline in 2022. The case of TreeBASE highlights that depositing data in a repository with a good reputation and track record is not enough. It is recommended that researchers place their data in redundant repositories. Fortunately, multiple good options currently exist, including Zenodo [67], Dryad [68], and GitHub. To ensure long-term access to phylogenetic and taxonomic information, we recommend adhering to FAIR data principles [69] and depositing data in redundant, stable repositories.

Following Chesters et al. 2024 [70] and to simplify phylogenetic synthesis, we also recommend that phylogenetic studies include a consistently formatted, machine-readable tree file (e.g Newick) with a clear file name. Taxon names in phylogenetic objects should be up to date and correspond to those in figures. When possible, canonical names (Genus_species or OTU names) should be used instead of coded names, even when associated with code-translation files [70].

Furthermore, up-to-date, crowd-sourced taxonomic information must remain openly accessible through AntWiki, AntWeb and AntCat [1,71,72]. In recent years, these portals have implemented human-verification systems to filter automated scraping traffic. While understandable from a security standpoint, these measures have made flexible, programmatic access to taxonomic catalog content more challenging.

## MATERIALS AND METHODS

All analyses were conducted with R (version 4.4.1). An extended version of the methods and the description of the *MacroPhyloMaker* R package are available in the Supplementary materials.

### Source ant taxonomy and phylogenies

We obtained taxonomy data from community-curated AntCat (antcat.org) via AntWeb’s API (antweb.org, accessed 20 November 2026) and phylogenetic trees from 59 studies in Table S1 (list of included studies), Table S2 (information for grafting genera) and Table S3 (information for grafting species).

As the backbone of the ant phylogeny, we used the tree inferred by Borowiec et al. (2025) under an independent clock with a 129 to 158 Ma soft-bound uniform prior on the age of Aculeata. This tree inferred relationships of ant genera using ultraconserved elements and showed a 127 Ma age for the MRCA of crown ants.

### Tip grafting

The obtained backbone trees contained 277 out of 348 currently recognized extant ant genera [71]. Phylogenetic information for the majority of the 71 additional genera exists (Table S2) and can be used to place them, resulting in a nearly complete generic backbone tree. Of these 71 genera, 13 cannot be confidently assigned as sister to a particular genus or clade. These genera are placed at random within larger clades based on the literature (Table S2).

We constructed this complete genus tree with a custom, semi-automated tip grafting procedure (Fig. 3), implemented in the R package *MacroPhyloMaker* developed for this study. Starting with the backbone chronogram and a grafting plan provided as a tab-delimited table (Table S2), which specified for each genus where it should be grafted, what the phylogenetic evidence for each placement is, and a grafting method (Supplementary methods). Applying this workflow resulted in the generation of a tree including all valid ant genera.

**Fig. 3.**
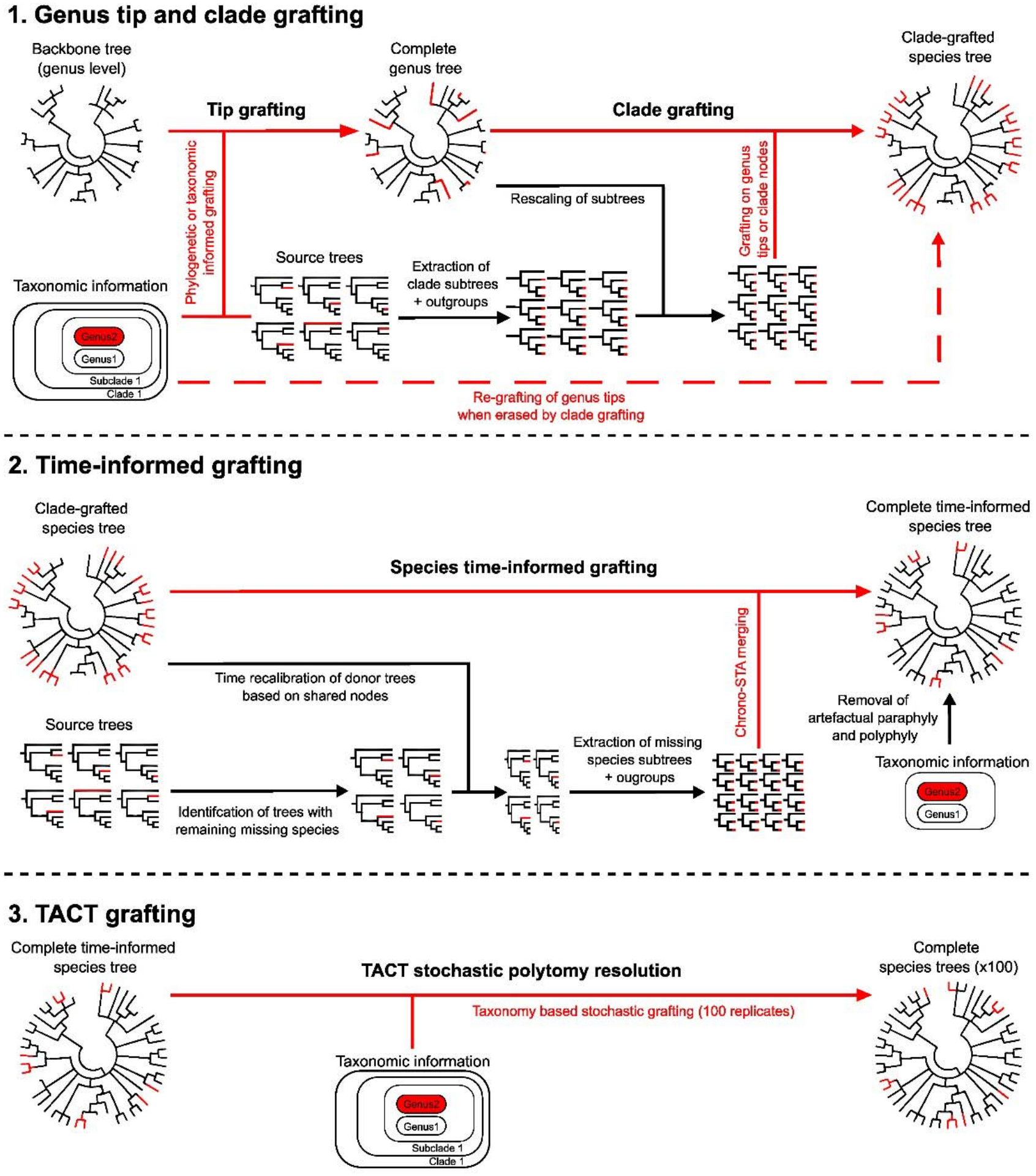
Graphical summary of the *MacroPhyloMaker* pipeline. The first row shows the genus and clade grafting steps. The second row shows the time-informed grafting step based on the Chrono-STA supertree method [42]. The third row represents the stochastic polytomy resolution step [51]. Red arrows represent grafting steps, described in red text. Black arrows represent other intermediate steps, described in black text.

### Clade extraction and grafting

To integrate species-level phylogenies into a genus-level backbone chronogram, we implemented a two-stage pipeline (Supplementary methods). First, we downloaded or obtained from authors published chronograms and phylograms (Table S1, S3).

We preprocessed the published trees by isolating the focal clade(s), randomly resolving polytomies, standardizing tip labels, updating taxonomy [71], and collapsing intraspecific duplicates. We then included a single outgroup tip from the sister clade based on minimum patristic distance to the clade tips. The resulting tree, comprising the clade subtree and one outgroup, is saved for subsequent chronogram fitting.

Before grafting, we scaled filtered source trees. If the source tree was a phylogram, we time-calibrated it before grafting using *chronos* [73] with model selection. We then rescaled the subtree to unit height and replaced the target tip or clade in the generic backbone with the scaled crown subtree (Fig. 3). After each graft, we also checked the grafted tree for ultrametricity and adjusted it if necessary. Because clade grafting overrode certain genus-level placements, we reconstituted missing genera in this tree with tip grafting (Table S4). Clade grafting resulted in a tree with 3,455 ant species (23.5% of all ant species).

### Species time-informed grafting

The clade grafting procedure described above places one (sub)tree per clade onto the backbone. However, many clades or genera are covered by several partially overlapping studies, and the taxonomic grafting must select a single source per clade. Therefore, species that occur in the discarded trees but not in the retained ones are left unplaced. To recover these remaining species, we implemented an additional, time-informed grafting stage (Supplementary methods) based on Chrono-STA [42]. Chrono-STA is a method that assembles a supertree by constructing a pairwise divergence-time supermatrix. For every pair of taxa that co-occur in at least one input tree, it records their divergence time, then averages these estimates across all trees in which the pair appears, and infers a new tree from the resulting averaged distance matrix. However, this approach comes with the drawback of introducing topological and temporal noise because of treating all source trees as equal and averaging across different calibrations. We therefore applied Chrono-STA only to incorporate species with available phylogenetic information that were omitted during clade grafting. The resulting tree combines species-completeness of supertree approaches with topological and temporal fidelity of grafting (Fig. 3).

For each source tree (Table S1), we first identified the species present in the source but absent from the reference tree obtained from the previous step. Because Chrono-STA averages divergence times across inputs, source trees must share a comparable timescale before merging to avoid introducing noise. We therefore recalibrated each selected source tree onto the reference timescale using penalized likelihood [73].

To limit the disturbance to the backbone tree, we decomposed recalibrated source trees to the minimal context needed to place missing species: missing species themselves along with up to two outgroup species shared with the backbone tree. The resulting subtrees were then merged with the reference tree using Chrono-STA. Applying time-informed grafting resulted in a tree with 4,345 taxa.

### Species stochastic grafting

Complete species-level phylogenies are important for understanding diversification rates and thus many macroevolutionary questions. Incomplete sampling of species can bias diversification rates [74,75], and there are many approaches to imputing missing terminals on trees (briefly outlined in Chang et al., 2020). Recent approaches that use algorithmic placement are referred to as stochastic polytomy resolution methods, implemented in tools such as PASTIS [76], CorSiM [77], and TACT [51].

To complete the tree against the current AntCat valid-species taxonomy [71], we used a grafting procedure using stochastic polytomy resolution in Taxonomic Addition for Complete Trees (TACT) [51]. We parsed valid binomial species from the AntCat TaxonName field and excluded trinomials, subspecies, scaffold taxa, and inconsistent taxonomy rows. We used TACT to stochastically add unsampled taxa and simulate branching times, and validated the final tree against the processed taxonomy. We repeated this procedure 100 times to obtain a set of taxonomically complete phylogenies with all 14,529 valid ant species.

### Accessing taxonomic and geographic bias

To investigate phylogenetic information coverage across taxonomic and geographic scales, we compared our 4,319-species tree against taxonomic and geographic data. From the list of valid ant species we downloaded [71], we assigned each species to its genus and to the corresponding tribe and subfamily, following the most recent available taxonomic information [1]. We then calculated, in each genus, tribe, and subfamily, the proportion of species represented in the species tree compared to the number of species in the clade (Fig. 1, Table S5, S6, S7).

At the geographical level, we assessed native species distributions from the list of presence by country (or regional subdivisions) in the GABI database [5]. For each country (or subdivision), we calculated the proportion of species represented in the species tree compared to the number of species in the region (Fig. 2).

## Supporting information

Dataset references

## Acknowledgments

We thank all the researchers, field assistants, and students who were involved in the collection of ant specimens and/or phylogenetic data over the past decades. We thank Bonnie B. Blaimer, Michael G. Branstetter, Maël Doré, and Thibault Latrille for their advice on phylogenetic methods. We also thank Sébastien Ollier for his help in retrieving taxonomic data from AntWeb/AntCat.

## Data, code, and materials availability

GitHub (https://anonymous.4open.science/r/macro-phylo-maker-project-FB37/) and Zenodo (https://doi.org/10.5281/zenodo.22108449) repositories associated with this project house phylogenies we were able to obtain and process, serving as the only publicly available repositories for some of them (Table S1). These repositories also house the *MacroPhyloMaker* package, including all the functions used in this study. The ant macrophylogenies (genus level, species-level, complete) are accessible at https://ant-tree.org/ and will be consistently updated as new data becomes available.

