## Supplementary material for "Assembling the ant tree of life through scalable phylogenetic synthesis"


Eddie Pérochon *et al.*

*Corresponding author. Email: eddie.perochon@unil.ch and marek.borowiec@colostate.edu


**This PDF file includes:**

Supplementary Text
Figs. S1
References

### Supplementary Text

#### *MacroPhyloMaker* R package

To carry out and enable others to use the workflow described in this study, we implemented it in a new R package *MacroPhyloMaker*, available on GitHub (https://github.com/marekborowiec/macro-phylo-maker-project). The package is built around ape, phytools, and data.table, as well as other dependencies, and includes versioning and automated tests. Full documentation and a reproducible vignette replicating the ant macrophylogeny published here are provided on GitHub (https://github.com/marekborowiec/macro-phylo-maker-project).

The package is meant to facilitate a workflow combining grafting, supertree approaches, and stochastic polytomy resolution for easy and reproducible construction of complete species-level phylogenies guided by user-friendly tabular input. *MacroPhyloMaker* is flexible and can be applied to any taxon given overlapping phylogenetic trees, a taxonomy authority table (list of valid taxa), and tabular grafting plan.

Multiple user-friendly R functions underpin the workflow. The wrappers run_tip_grafting and run_clade_grafting provide a flexible, table-driven interface for grafting tips and clades onto existing phylogenies. Tips and clades can be placed as sisters to a single tip, sisters to a named clade, or randomly within a clade, with placement and crown depths drawn from a beta distribution constrained by user-specified fractional depth bounds or based on outgroup information. This allows grafting to range from exact positional attachment to realistic placements with controlled uncertainty. The function run_chronosta_grafting implements the time-informed grafting stage via *Chrono-STA* [1], wrapping recalibration, subtree reduction, pre-fusion, and monophyly restoration into a single call. Finally, the wrapper function run_tact_grafting facilitates stochastic polytomy resolution in *TACT* [2]. Each step can be disabled independently. Additional functions developed for *MacroPhyloMaker* facilitate easy extraction of clades and outgroups from existing trees, processing of taxa names according to taxonomy tables, and plotting and logging output.

#### Ant trees for comparative biology

Ant trees assembled for this project are available at https://ant-tree.org and will be updated periodically as new phylogenetic and taxonomic information becomes available. The downloadable trees include a complete chronogram of 348 ant genera, tree with 4,345 tips with phylogenetic information available, and a set of 100 complete species-level (14,529 valid species) trees assembled using stochastic polytomy resolution (see below).

Following *MacroPhyloMaker* installation and setup, the user can reproduce or modify the full workflow used to generate our ant trees using commands at https://github.com/marekborowiec/macro-phylo-maker-project/tree/#replicating-the-ant-macrophylogeny-workflow-from-the-paper. All input and extracted focal trees are available on GitHub under https://github.com/marekborowiec/macro-phylo-maker-project/tree//project/published.

#### Genus and species table-guided tip and clade grafting

To assemble ant trees we started with a backbone chronogram and a grafting plan provided as a tab-delimited table (Table S2, S3, S4), which specified for each tip (genus or species), where it should be grafted, what the phylogenetic evidence for each placement is, and a grafting method. Grafting methods include sister to a specific tip, sister to a clade, or randomly within a clade.

Position along the chosen edge is controlled by drawing from beta-distribution parameters (shape1, shape2) and fractional depth bounds (min_frac, max_frac), introducing uncertainty in attachment depth. Seed number is specified for reproducibility. To more precisely control grafting, the input table specifies whether terminal and/or stem edges are eligible for clade placements. We first used the 2025 Borowiec et al. tree [3] as genus-level backbone and tip-grafted 71 missing genera based on phylogenetic information available in the literature (Table S2). Of the 71 genera, only 13 could not be placed as sister to a particular tip or clade with relative confidence. These genera were placed at random within clades where they are most likely to belong (Table S2) and their placement was controlled by a seed number for reproducibility. This resulted in a complete (as of August 2026) time-calibrated tree of ant genera.

To integrate species-level phylogenies into this genus-level chronogram, first downloaded or obtained from authors published chronograms and phylograms (Table S1, S3). These trees were processed to isolate the focal clade(s) and, where possible and useful for correct placement, a single outgroup tip. This step ensures compatibility with downstream time calibration and stem-aware grafting. Table S2 contains genus-level grafting information, and the corresponding file used in the workflow can be accessed at https://github.com/marekborowiec/macro-phylo-maker-project/blob/master/project/tables/grafted_genera.tsv.

We preprocessed the published trees by randomly resolving polytomies and assigning small positive values to zero-length branches to ensure stable MRCA detection. We standardized tip labels for the focal clade to canonical *Genus_species* format, removing specimen codes and qualifiers such as “cf” or “nr”. We collapsed intraspecific duplicates by retaining the tip closest to the species MRCA when monophyletic, or the tip with the smallest total patristic distance when non-monophyletic. A single outgroup tip is then selected from the sister clade based on minimum patristic distance to the clade tips. The resulting tree, comprising the focal clade subtree and one outgroup, is saved for subsequent chronogram fitting. Where necessary, we made manual updates to the taxonomy of tips contained in the trees. We also processed each such source tree by filtering it to ensure species lists match authoritative taxonomy, dropping tips absent from the latest downloadable AntWiki data [4]. The AntWiki data used in this workflow was accessed and archived on 2 August 2026 and can be found here: https://github.com/marekborowiec/macro-phylo-maker-project/blob/master/project/tables/antwiki-valid-species-2Aug2026.txt. All input and extracted focal trees are available on GitHub under https://github.com/marekborowiec/macro-phylo-maker-project/tree/master/project/published.

We scaled filtered source chronograms before grafting. If the source tree was a phylogram, we time-calibrated it before grafting using *chronos* [5] with model selection. Where the nearest outgroup identity overlapped between backbone and source trees, the outgroup tip provided an estimate of stem length relative to total depth (stem + crown), yielding a stem fraction $r$. We rescaled the crown subtree to unit height and stored as a reusable template. We then replaced the target tip or clade in the generic backbone with the scaled crown subtree (Fig. 3), positioned along the backbone edge computed as $(1 - r) \times edge\ length$, preserving relative stem depth. After each graft, we also checked the grafted tree for ultrametricity and adjusted if necessary. In cases where outgroup placement was not possible, appropriate, or necessary for placement of a grafted clade, we replaced the MRCA clade in the backbone with the focal source clade (crown versus outgroup stem_mode in clade grafting table). The clade grafting table used for this step is Table S3.

Because clade grafting overrode certain genus-level placements (this happens when, for example, a rare genus was placed in the backbone tree, but it was absent from the source tree used for grafting), we reconstituted missing genera in this tree using the tip grafting table (Table S4).

Both tip and clade grafting procedures are iterative such that following each grafting table row/step (for a tip or clade) the tree becomes backbone input for the next tip/source tree. Clade grafting with taxonomic validation resulted in a tree with 3,455 ant taxa (23.5% of all valid ant species).

#### Time-informed grafting

The clade grafting procedure described above places one (sub)tree per clade onto the backbone. However, many clades or genera are covered by several partially overlapping studies, and the taxonomic grafting must select a single source per clade. Therefore, species that occur in the discarded trees but not in the retained ones are left unplaced. To recover these remaining species, we implemented an additional, time-informed grafting stage based on Chrono-STA [1]. Chrono-STA is a method that assembles a supertree by constructing a pairwise divergence-time supermatrix. For every pair of taxa that co-occur in at least one input tree, Chrono-STA records their divergence time, then averages these estimates across all trees in which the pair appears, and infers a new tree from the resulting averaged distance matrix. This approach is straightforward and seems to provide accurate results in cases of low species overlap among trees [1]. However, this approach comes with the drawback of introducing topological and temporal noise because of treating all source trees as equal and averaging across different calibrations. We therefore applied Chrono-STA only to incorporate species with available phylogenetic information that were omitted during grafting due to overlap among studies and the need to select a single source tree. The resulting tree combines species-completeness of supertree approaches with topological and temporal fidelity of grafting (Fig. 1).

For each source tree (Table S1), we first identified the species present in the source but absent from the reference tree obtained from the previous step (missing species) and quantified the overlap (shared species) between the two. Because Chrono-STA averages divergence times across inputs, source trees must share a comparable timescale before merginavoid introducing noise. We therefore recalibrated each selected source tree onto the reference timescale using penalized likelihood (chronos, correlated-rates model). We defined calibration nodes as internal nodes shared between the source and the reference. We scaled the number of calibration nodes retained with tree size (a fixed fraction of internal nodes, bounded by a floor and a ceiling for large trees), with nodes prioritized by the number of shared descendants so that calibrations anchor large, robust clades. We removed contradictory parent-child constraints before calibration.

To limit the disturbance to the backbone tree, we decomposed recalibrated source trees to the minimal context needed to place missing species: missing species themselves along with up to two outgroup species shared with the backbone tree. We then identified subtrees that shared species among themselves rather than with the reference alone, meaning that the same species appeared in two or more subtrees simultaneously. We pre-fused each such group into a single unit using Chrono-STA before the final merge. Merging them into coherent units allows us to avoid competing placements of the same species in the final step.

The resulting subtrees were then merged with the reference tree using Chrono-STA. Finally, because the merge operates without topological constraints and can occasionally introduce genus-level non-monophyly, we restored monophyly after merging: genera that were monophyletic in the complete taxonomic grafting tree but became para- or polyphyletic after grafting had their intruding and outlying tips removed, whereas genera already non-monophyletic in the reference were left unchanged. Applying time-informed grafting resulted in a tree with 4,345 taxa, including 4,319 valid species (29.7% of all ant species) and 26 tips represented by code names, retained to ensure all genera are represented, for some of which only morphospecies have been included in phylogenetic studies.

Source trees for Chrono-STA grafting can be found at https://github.com/marekborowiec/macro-phylo-maker-project/tree/master/project/chronosta/source_trees.

#### Stochastic polytomy resolution

To complete the tree against the current valid-species taxonomy, we used a grafting procedure using stochastic polytomy resolution in Taxonomic Addition for Complete Trees (TACT) [2]. This method assigns taxa at random to a phylogenetic tree using taxonomic information (in this case genus affinity) while accounting for among-lineage diversification rate variation. We used TACT to stochastically add unsampled taxa and simulate branching times and validated the final tree against the processed taxonomy. This workflow produced a taxonomically complete phylogeny. Since the placement of taxa without phylogenetic information is unknown and TACT places them at random within genera, we generated a distribution of 100 trees to account for uncertainty in any downstream analyses.

#### Validation of macrophylogeny against source trees

To assess how faithfully the assembled macrophylogenies (after clade- and time-informed graftings) reproduce the relationships in the original studies, we compared them to each source tree (Fig. S1). For every source tree (Table S1), we pruned both the source and the macrophylogeny to their set of shared species, ensuring that each comparison was made on an identical taxon set.

On each pruned pair, we computed four complementary distance metrics : (1-2) the Robinson-Foulds (RF) distance and its branch-length-weighted variant (wRF), which quantify topological and combined topological-temporal disagreement [6]; (3) the Pearson correlation between patristic (phylogenetic) distances of all species pairs (PDcor), which captures agreement in relative divergence depths; (4) and the quartet distance (Quartet), which compare the topologies for sets of four species, quantifying similarity in recent history [7]. Distances were normalized so that values are comparable across source trees of different sizes. For RF, wRF, and Quartet, we transformed the distance metric to a similarity metric by calculating 1- each metric. The distribution of metrics across all source trees summarizes the overall accuracy of the macrophylogeny relative to the evidence it integrates (Fig. 4).

Our method shows excellent performance in conserving the topology and distances of the original tree set (Fig. S1). As expected, the clade grafting and time-informed procedures perform very well in both of these domains, with all evaluation comparison metrics medians above 93% (except wRFsim, 80%) for both methods.

The remaining observed differences between source trees and macrophylogeny are due to several factors. First, species from a particular source tree, even though present in the macrophylogeny subset we compare it with, are not necessarily directly grafted from this source tree. Some of them could have been grafted from other source tree(s) that also contain them. If these source trees differ in topology or calibration, it can generate differences in our metrics when comparing them with the macrophylogeny. Second, for source trees containing several genera, we extracted genus-level (or other clade) subtrees for clade- and time-informed graftings, which suppressed the internal topology (inter-genus or inter-clade branches) of these trees. This led to increased observed differences when the final macrophylogeny differed from these source trees in internal topology.

Then, in cases of taxonomic overlap of subtrees (for example, two subtrees of the same genus from two different sources), we had to select only one of these during the clade grafting process. This subtree’s topology is therefore strongly conserved, whereas the other(s) overlapping subtree(s) have less impact on the macrophylogeny. If their topology differs from the clade grafted subtree, this can generate important differences in our evaluation metrics. Finally, the wRFsim metric weights the RFsim metrics with branch length differences. As we rescaled (during clade grafting) and recalibrated (during time-informed grafting) source trees for them to match the backbone calibrations, we generated differences in branch lengths compared to the original versions of source trees. This explains the observed, often minor, differences in wRFsim. Only a few source trees exhibit significant differences with the macrophylogeny, highlighting that the reference backbone we use is an accurate source of time calibration that can be reliably used in our workflow.

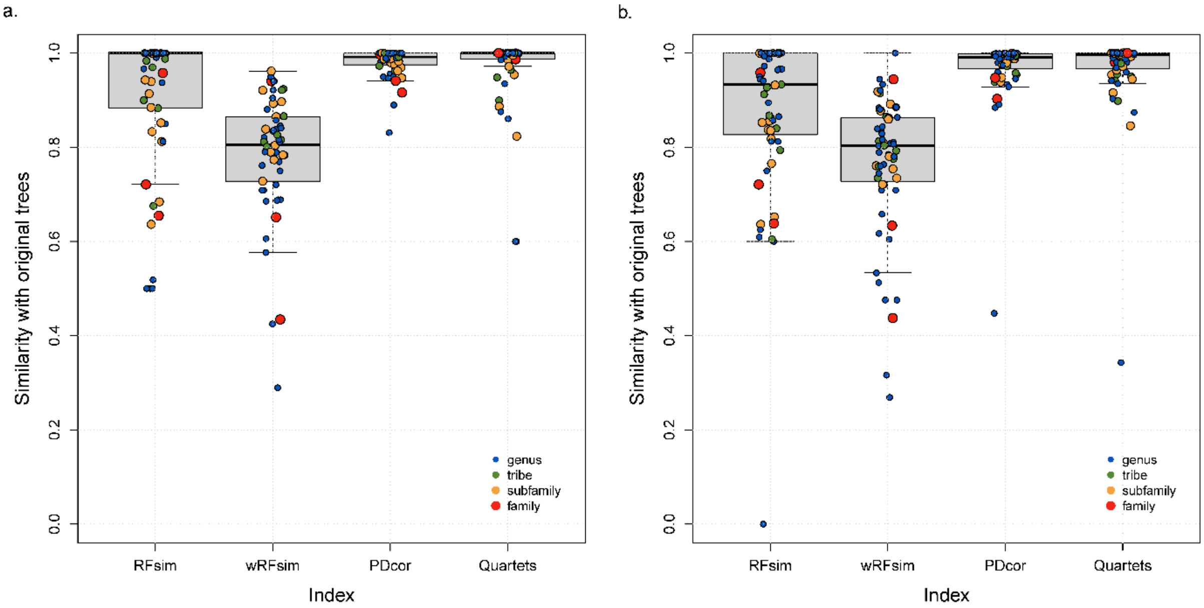


**Fig. S1.**
**Similarity index of ant macrophylogenies compared to the original tree set.** (a.) Comparison of original trees versus the clade-grafted tree (n = 3,455 tips). (b.) Comparison of original trees versus the time-informed grafted tree (n = 4,345 tips). RFsim = 1-Robinson-Foulds distance; wRFsim = 1- weighted Robinson-Foulds distance; PDcor = Pearson correlation coefficient of phylogenetic distances of all species pairs; Quartets = quartet distance. Color and size of points correspond to the taxonomic scale of original trees.
